# Dual-Fluorescent Murine Neuroblastoma Cell Line for the Evaluation of Genome Editing Tools

**DOI:** 10.64898/2026.12.21.775689

**Authors:** Eimina Dirvelyte-Valauske, Neringa Daugelaviciene, Vilius Kasparas Kasparavicius, Rugile Tuskaite, Simonas Kutanovas, Urte Neniskyte

## Abstract

**Background:** The continuous emergence of novel genome editors and different CRISPR-Cas orthologs requires robust, quantitative models for benchmarking and rapid comparison of editing performance. Various molecular biology and sequencing methods are available to assess genome-editing efficacy *in vitro*; however, they either require specialised equipment, are expensive, or are only semi-quantitative. Targeting fluorescent reporters enables rapid, sensitive, and broad-range assessment of genome editing outcomes in mammalian cells using widefield fluorescence microscopy. However, typically such fluorescent reporters are designed in unspecialised cell lines, such as HEK293 cells, which do not represent cell types with specific functions and lack the ability to differentiate.

**Methods:** To address these limitations, we aimed to develop a spatially resolved dual-fluorescent neuronal lineage cell reporter to enable faster application of state-of-the-art genome-editing technologies. We generated a stable Neuro-2a reporter cell line using CRISPR/Cas9-mediated homology-directed repair to knock-in a fluorescent reporter cassette at the *Rosa26* safe-harbour locus. We characterised EGFP and mRuby2 expression in the line and investigated the use of puromycin to maintain a homogeneous cell population. We then evaluated the reporter cell line for SpCas9 and SaCas9 nucleases and SaCas9 prime editors, delivered as ribonucleoprotein complexes, plasmids, or adeno-associated viral particles.

**Results:** A homogeneous dual-fluorescent cell population was obtained in the established stable cell line, with EGFP localised to all nuclei and mRuby2 at the cell membrane. Cell region-specific distribution of fluorescent proteins was maintained after differentiating cells into neurons. Puromycin at 0.5 μg/ml concentration was found to induce higher EGFP fluorescence intensity without significant cytotoxicity and could be applied in future experiments to improve the detection of subtle EGFP fluorescence changes. SpCas9 and SaCas9 knocked out their EGFP or mRuby2 targets in single knock-out and double knock-out experiments using various delivery modalities, while SaCas9 prime editor exchanged EGFP to BFP in sparse cell population.

**Conclusions:** We have demonstrated that the developed genome-encoded EGFP and mRuby2 fluorescent reporter mouse neuroblastoma cell line is suitable for assessing genome-editing outcomes of different CRISPR-Cas9 orthologs at either of the two fluorescent reporters, with the other one serving as an internal control. Developed cell line enables testing of standard and novel genome editors with different delivery methods and allows two editors to be benchmarked in parallel through multiplexed editing.

## Background

The continuous discovery of new CRISPR-Cas variants and other genome editors requires robust, quantitative models for benchmarking, comparison, or rapid optimisation of editing performance. Several methods are available to assess genome editing efficiency in vitro, each with distinct advantages and limitations. The T7 Endonuclease I (T7E1) assay is a simple, inexpensive, and widely used approach. However, it is only a semi-quantitative method that exhibits non-linearity, a limited range of detection and dependence on the type of repair product at the double-strand break (DSB) (1). Sanger sequencing with TIDE (2) or ICE (3) quantitative indel analysis provides more accurate quantification of insertion and deletion frequencies; however, it fails to correctly identify lower editing efficiencies (1,4). The most accurate and versatile quantitative methods are ddPCR and next-generation sequencing, although they are expensive and require specific equipment (1,4).

As an alternative to molecular-based quantification methods, transient expression (5–7) or stable (8,9) fluorescent reporter systems enable rapid, sensitive, and broad-range assessment of genome editing outcomes in living cells (4). Fluorescent reporters with transient plasmid expression are limited by variable transfection efficiency, plasmid copy number differences and a lack of genomic context, as editing of episomal DNA does not fully reflect editing at endogenous chromosomal loci (10). Stable reporter-expressing cell lines are more reproducible, robust and preserve the genomic context of the target (11), which is relevant when starting to optimise the genome-editing method. Stable cell reporter lines are commonly generated through lentiviral integration (12) or targeted genome-engineering approaches such as CRISPR-mediated homology-directed repair (HDR) (13,14). A large proportion of currently reported fluorescent reporter cell lines have been established in HEK293-derived cell background (5,8), which are easy to work with and widely used to validate novel genome editors (15–17). However, they do not represent cell types with specialised functions or the ability to differentiate, such as neuronal cells. Because of the limited availability of robust, versatile, and easy-to-transfect neuronal-like cell models, new genome-editing systems remain underexplored in neuronal cells despite their importance for applications in various potential therapeutics for the nervous system. Neuro-2a cells are immortalised mouse neuroblasts with the ability to differentiate into neuron-like cells (18). They have been increasingly adopted as a neuronal model for validating and applying genome editing technologies, complementing studies performed in more generic cell backgrounds (19,20).

Several Neuro-2a-based fluorescent reporter cell lines have been established using CRISPR-mediated homology-directed repair (HDR) (21), including models expressing one or two fluorescent proteins (13,14,22). However, such dual-fluorescent reporter systems typically lack spatial compartmentalisation of fluorescent signals, which could enable more precise identification of editing outcomes while providing an internal control within the same cell (23).

To address these limitations, we aimed to develop a spatially resolved dual-fluorescent neuronal lineage cell reporter that enables faster application of the latest genome-editing technologies by providing an internal fluorescent reference within the same cell or enabling the multiplexed benchmarking of two distinct genome editors. We generated a stable Neuro-2a reporter cell line using CRISPR/Cas9-mediated homology-directed repair to knock-in a reporter cassette at the *Rosa26* safe-harbour locus. We confirmed that the developed cell model retained its ability to differentiate into neuron-like cells with distinct EGFP fluorescence in the cell nuclei and red mRuby2 fluorescence at the cell membrane. We further demonstrated the utility of this model by evaluating various widely used genome editors, such as SpCas9 and SaCas9 nucleases, SaCas9 prime editor, as well as multiplexed editing with two Cas9 orthologs. We also explored its compatibility with different delivery modalities, including ribonucleoprotein (RNP) complexes, plasmid-based expression, and adeno-associated viral (AAV) delivery, highlighting the versatility of the cell model as a platform for benchmarking genome-editing technologies in a neuronal context.

## Materials and methods

### Plasmids

Genome editor-encoding plasmids were generated using standard molecular cloning approaches and Golden Gate assembly. To create an additional SaCas9 PAM recognition site for prime-editing of enhanced green fluorescent protein (EGFP) into enhanced blue fluorescent protein (BFP), we used site-directed mutagenesis by overlap extension to introduce a silent one-nucleotide mutation in the *EGFP* sequence, resulting in *EGFP^C204A^*. pX601-AAV-CMV::NLS-SaCas9-NLS-3xHA-bGHpA;U6::BsaI-sgRNA (Addgene #61591) plasmid with our improved flip and extend scaffold (24,25) (GTTATAGTACTCTGTAATGAAAATTACAGAATCTACTATAACAAGGCAAAATGCCGTGTTTATCTCGTCAACTTGTTGGCGAGATTTTTTCTAG) (Additional table 1) was used to clone *EGFP* and *Rosa26* safe-target sgRNAs with Golden Gate reaction, resulting in pAAV plasmids encoding SaCas9 with two specific sgRNAs, either *EGFP* targeting, or safe target control. pSpCas9 plasmids were obtained from the pX330-U6-Chimeric_BB-CBh-hSpCas9 plasmid (Addgene #42230) by inserting Rosa26 and mRuby2 targeting or non-targeting spacer duplexes via a Golden Gate reaction (Additional Tables 1 and 2).

All other plasmids were cloned using the EMMA (Extensible Mammalian Modular Assembly) toolkit according to the developer’s recommendations (26). Briefly, EGFP, mRuby2, SaCas9 nuclease, SaCas9 nickase, linker, MMLV-RT, CMV promoter, EF-1-α promoter, mU6 promoter, hU6 promoter, WPRE3 polyA (Addgene #61463 (27); #163509 (28)), left HA, right HA, P2A, NLS, palmitoyl signal, SA (29) sequences were amplified by PCR and cloned into part-entry vectors by Golden Gate assembly as described before (26). Synthetic oligonucleotide duplexes encoding guide sequences were designed and cloned into the appropriate part-entry vector under the murine or human U6 promoter by Golden Gate assembly (SaCas9 spacer for *EGFP*: CCCTCGTGACCACCCTGACCTA; RTT, PBS and linker 3‘ extension of SaCas9 PE pegRNA for GFP to BFP conversion: AAGCACTGCACGCCGTGGGTCAGGGTGGTCACGTAACACAA; spacer for Rosa26 safe target: CTCGATGGAAAATACTCCGAG) (Additional tables 1, 2). Selected parts were assembled by Golden Gate into final vectors, resulting in plasmids pSaCas9_Target-EGFP, pSaCas9_SafeTarget_Rosa26, pSaPE, pSaCas9-sgRNA-Rosa26, pSaCas9-sgRNA-GFP, pHDR_Template, pAAV_SaCas9_Target_EGFP, pAAV_SaCas9_SafeTarget_Rosa26. Recombinant plasmids were transformed into *E. coli*, purified, and verified by Sanger or Nanopore sequencing. Validated plasmids were subsequently used to transfect Neuro-2a cells.

### Cultivation of mammalian cell lines

Neuro-2a (RRID:CVCL_0470) and HEK 293T/17 (RRID: CVCL_1926) cell lines were purchased from American Type Culture Collection (ATCC). Human embryonic kidney HEK293T cells were maintained in T25 flasks with Dulbecco’s Modified Eagle’s Medium (DMEM) supplemented with GlutaMAX™, 5% fetal bovine serum (FBS), 100 U/ml penicillin, 100 µg/ml streptomycin, and 1% non-essential amino acids (Thermo Fisher Scientific). Mouse neuroblastoma Neuro-2a cells were cultured in Minimum Essential Medium (MEM) supplemented with 1x non-essential amino acids and 1mM sodium pyruvate, 10% FBS, and 100 U/ml penicillin, 100 µg/ml streptomycin.

Cells were maintained at 37 °C and 5% CO_2_. The cells were harvested using TrypLE™ solution. All cell culture reagents were from Thermo Fisher Scientific.

### The generation of a stable Neuro-2a KI: EGFP-mRuby2-PuroR cell line

Neuro-2a cells were transfected with SpCas9 and sgRNA encoding plasmid together with HDR template plasmid using Lipofectamine 3000 (Thermo Fisher Scientific). Twenty-four hours after transfection, the culture medium was supplemented with puromycin at 1.5 µg/ml. The medium was changed every 2 days for 14 days in total to enrich cells with the knocked-in construct.

Afterwards, serial dilution was used as described before (30) to obtain a homogeneous cell population stably expressing an integrated HDR template. To confirm the homogeneous dual reporter fluorescence in the obtained cell line, cells were plated at a density of 10 000 cells/cm^2^ onto 8-well plates with #1.5 cover glass bottom (Cellvis) that were pre-coated with poly-L-lysine (0.001% in PBS) for at least 20 min. at 37 °C. Twenty-four hours after plating, the cells were investigated using Leica TSC SP8 confocal microscope with a 63× HCX PL APO oil immersion objective, NA 1.4.

### Confirmation of genomic integration

Genomic DNA was extracted from wild-type and knock-in Neuro-2a cells using the GeneJET genomic DNA extraction kit (Thermo Fisher Scientific). Extracted DNA (100 ng) was used for a PCR reaction using Phire Hot Start II polymerase master mix (Thermo Fisher Scientific). Left homology arm integration into the genome was confirmed with F: 5′-AAGGGAGCTGCAGTGGAGTA-3’ and R: 5’-CGGTGGTGCAGATGAACTTC-3’ primers, where the forward primer binds to the genomic *Rosa26* locus upstream and the reverse primer binds to EGFP. Right homology arm integration into the genome was confirmed with F: 5′-AAGACCGTCGGGAACATCAAG-3’ and R: 5’-CCAGCTACAGCCTCGATTTG-3’ primers, where the forward primer binds to the mRuby2 gene and the reverse primer binds to the genomic *Rosa26* locus downstream. Received amplicons were analysed by 1% agarose 1×TAE DNA electrophoresis. DNA electrophoresis gels were imaged using a Bio-Rad ChemiDoc imaging system.

### Neuro-2a KI: EGFP-mRuby2-PuroR cell line differentiation

To induce neural-like cell differentiation, Neuro-2a knock-in cells were plated onto plastic 24-well plates (Thermo Fisher Scientific) at a density of 10 000 cells/cm^2^. After 24 hours, the cell medium was replaced with differentiation medium consisting of MEM supplemented with 1× non-essential amino acids (Thermo Fisher Scientific), 1 mM sodium pyruvate, 1% FBS, and 20 µM retinoic acid (31). The medium was changed every 2 days for a total of 5 days. Neurite growth was observed on days 1, 3 and 5 after differentiation started under an Olympus IX83 widefield microscope using a 20× objective.

### Neuro-2a KI: EGFP-mRuby2-PuroR cell line treatment with puromycin

Cells were plated on a 24-well plate with #1.5 glass-like polymer coverslip bottom (Cellvis) at a density of 15 000 cells/cm^2^. After 24 hours, the cell maintenance medium was replaced with medium containing puromycin at different concentrations: 0.25, 0.5, 1, and 1.5 µg/ml. After 48 or 72 hours of puromycin addition, cells’ nuclei were stained with Hoechst 33342 (Sigma) at 10 µg/ml and incubated for 10 min at RT. For dead cell percentage analysis, cells were also stained with Sytox Red dye (Thermo Fisher Scientific) at 100 µM. Cell density, dead cell count, and EGFP fluorescence were investigated under an Olympus IX83 widefield microscope using a 20× objective.

### CRISPR-Cas9 genome editing on Neuro-2a KI: EGFP-mRuby2-PuroR cell line

Cells were plated on a 24-well plate with a #1.5 glass-like polymer coverslip bottom (Cellvis) at a density of 10 000 cells/cm^2^. After 24 hours, cells were transfected using Lipofectamine 3000 with 1 µg of plasmids encoding SaCas9 nuclease together with sgRNAs targeting EGFP, either the safe target Rosa26 control or SaCas9 prime editor with pegRNA for EGFP-to-BFP conversion. For the multiplex experiment, 1 µg of each plasmid was used for co-transfection of the SpCas9 or SaCas9 encoding plasmid with its corresponding guides for EGFP, mRuby2 or safe-target for the Rosa26 locus and a non-targeting guide. For SpCas9 ribonucleoprotein complex transfection, Lipofectamine CRISPRMAX (Thermo Fisher Scientific) was used. Each reaction used 1.25 µg of TrueCut v2 Cas9 (Thermo Fisher Scientific) and 240 ng of synthetic TrueGuide sgRNA (Thermo Fisher Scientific). Two different synthetic guides were used: TrueGuide™ sgRNA Negative Control, non-targeting 1, #A35526, and custom TrueGuide™ sgRNA with target sequence of GGGCGAGGAGCTGTTCACCG. For prime-editing experiments, 5 days after transfection, cells were stained with Hoechst 33342 at 10 µg/ml and incubated for 10 min at RT and imaged under an Olympus IX83 widefield microscope using a 10× objective. For EGFP or mRuby2 knock-out experiments, 3 and 5 days after transfection, cells were stained with Hoechst 33342 at 10 µg/ml and incubated for 10 min at RT and imaged under an Olympus IX83 widefield microscope using 20×/0.45NA air objective.

### Adeno-associated virus production

The recombinant adeno-associated viruses (AAVs) expressing SaCas9 and sgRNA were produced and purified as described previously (32). For viral packaging, HEK293T cells were plated at a density of 6 × 10^4^ cells/cm^2^. After 24 h, the cells were triple-transfected with three plasmids: 1) pAAV encoding the SaCas9 nuclease with EGFP or Rosa26 targeting sgRNAs, 2) capsid-encoding plasmid pDJ(RC91) (33) (received from Stanford University), and 3) helper plasmid XX6-80 (received from The National Gene Vector Biorepository, NGVB) at the ratio of 1:4:2, with a total of 40 μg of DNA per dish. The transfection was mediated by polyethylenimine (linear, MW 25 000, Sigma Aldrich). Culture medium was collected at 72 hours post-transfection, and both the medium and cells were harvested at 120 hours post-transfection. Viral particles were isolated from the culture medium and cell lysate and purified by iodixanol density-gradient ultracentrifugation. The AAV-containing fraction was concentrated and buffer-exchanged using Amicon Ultra centrifugal filter units (100 kDa; Merck Millipore) with DPBS containing 0.001% Pluronic F-68. The final AAV preparation was collected in 250–300 µl of DPBS. AAV titer was determined by quantitative PCR using SYBR Green and SaCas9 gene-specific primers (with F: 5′-GCGACGAGAAGAATCCCCTG-3’, R: 5′-CGTCGGTGATGTCCAGATGG-3’). A linearised pAAV plasmid encoding the SaCas9 nuclease with EGFP was used as a standard. In brief, to degrade any unpacked DNA, DNase I was added and then inactivated with EDTA. Viral DNA was released using proteinase K and detected by qPCR. The obtained Ct values were used to determine AAV titers.

### AAV-mediated CRISPR-Cas9 genome editing on Neuro-2a KI: EGFP-mRuby2-PuroR cell line

Cells were plated on a 24-well plate with a #1.5 glass-like polymer coverslip bottom (Cellvis) at a density of 10 000 cells/cm^2^. After 24 hours, the medium was changed to a 2% FBS-containing medium, and cells were transduced with 10^10^ vg of DJ AAVs encoding SaCas9 nuclease with either EGFP or Rosa26 (Safe-target) targeting sgRNA guides. After 24 hours, the medium was changed to a full growth medium. Three days after the first transduction, the cell medium was changed to a 2% FBS-containing medium, and cells were transduced with 10^10^ vg of DJ AAVs for a second transduction. The next day, the medium was changed to a full growth medium. Three days after the second transduction, cells were fixed with 4% paraformaldehyde (PFA) in PBS for 20 min. at RT. After rinsing with PBS, residual PFA was quenched with 30 mM glycine in PBS, and the cells were washed twice with PBS. Afterwards, cells were incubated with primary polyclonal chicken anti-hemagglutinin (HA) antibody at 1:200 dilution (AvesLabs, USA) in PBS for 1 hour on a shaker at RT. Following three washes with PBS, the cells were incubated with secondary goat anti-chicken Alexa Fluor 647 antibodies (Thermo Fisher Scientific, USA) at 1:500 in PBS for 1 hour on a shaker at room temperature. The nuclei were counterstained with DAPI at 1 μg/ml (Sigma, USA) for 10 min at RT. After three more washes with PBS, cells were imaged using a 20×/0.45 NA air objective for quantitative imaging and a 60×/1.20 NA oil objective for qualitative imaging on an Olympus IX83 widefield microscope (n = 4-6 images per well; all conditions were repeated in triplicate).

### Microscopy image analysis

Microscopy images were analysed using the open-source CellProfiler software (34). The integrated intensity of EGFP fluorescence, cell density, and Sytox-positive cells were measured in each image (n = 10–15 images per condition; all conditions were repeated in duplicate across 4 or 6 independent experiments). Firstly, the *ColorToGray* function was used to split channels.

The *IdentifyPrimaryObjects* function was used with the Hoechst 33342 channel to identify cells. EGFP fluorescence intensity was measured in each identified cell by using the *MeasureObjectIntensity* function. To identify dead cells, an additional *IdentifyPrimaryObjects* function was used on the Sytox Red channel. The *RelateObjects* function was used to identify cells with both Sytox Red and Hoechst 33342 fluorescence. Dead cell percentage per image was quantified using the *CalculateMath* function. Cell count, dead cell percentage, and EGFP fluorescence intensity per cell per image were exported using the *ExportToSpreadsheet* function.

For EGFP knock-out experiments, the *ColorToGray* function was used to separate the individual fluorescence channels. Cells were identified using the *IdentifyPrimaryObjects* function based on the Hoechst 33342 channel. EGFP- and mRuby2-, or HA-positive cells were independently

identified using the *IdentifyPrimaryObjects* function on the corresponding fluorescence channels. The *RelateObjects* function was then used to associate EGFP- or mRuby2-positive objects with Hoechst 33342- or HA-positive nuclei, thereby identifying cells positive for either fluorescent reporter. The percentage of EGFP- or mRuby2-positive cells per image was calculated using the *CalculateMath* function and exported for further analysis using the

*ExportToSpreadsheet* function.

For multiplex editing experiments, an additional *FilterObjects* function was used to discard nuclei positive for both EGFP and mRuby2 markers. The percentage of EGFP- and mRuby2-negative cells per image was calculated using the *CalculateMath* function and exported for further analysis using the *ExportToSpreadsheet* function. Editing efficiency was defined as the proportion of reporter-negative cells after the editing. It was calculated for each reporter by comparing the fraction of reporter-positive cells in the sample treated with the targeting gRNA to that in the matching safe-target control (same total amount of plasmid DNA), which corrects for cells that were reporter-negative regardless of editing. This ratio gives the fraction of reporter-expressing cells that remained positive; subtracting it from 1 yields the fraction that became reporter-negative, which was expressed as a percentage. Calculations were done separately for each biological replicate.

### Statistical Analysis

Statistical analysis was conducted with GraphPad Prism version 11.1.0 for Windows (GraphPad Software, USA). A significance level (α) of 0.05 was selected for the study. Data normality was assessed using the Shapiro-Wilk test. For comparing two groups with normally distributed data, a paired t-test was used. For comparing three or more groups with normally distributed data, repeated measures one-way ANOVA or two-way ANOVA with Tukey’s *post-hoc* tests were employed. *p* values < 0.05 were considered significant. Data are presented as mean ±standard error of the mean from 4 independent biological experiments unless otherwise indicated.

## Results

### The generation of a spatially resolved dual-fluorescent Neuro-2a knock-in cell line

To facilitate the evaluation and comparison of genome-editing approaches, we aimed to establish a stable reporter cell line that enables quantitative monitoring of editing outcomes. We generated a spatially resolved dual-fluorescent Neuro-2a reporter cell line through CRISPR-mediated homology-directed repair (HDR) (21) (Fig. 1). The reporter cell line was generated by targeted integration of a donor cassette into the safe-harbour *Rosa26* locus using CRISPR/Cas9-mediated homology-directed repair (HDR) (Fig. 1A). A SpCas9 expression plasmid together with a Rosa26-specific sgRNA was used to introduce a double-strand break at the target locus. The HDR donor construct contained the reporter cassette flanked by 157 bp and 402 bp left and right homology arms, respectively, to promote precise integration via homologous recombination. To enhance HDR efficiency with double-stranded DNA donors, a SpCas9-sgRNA target sequence was incorporated downstream of the right homology arm to enable donor plasmid linearisation after transfection (35,36). The donor cassette was designed to distinguish transient transfection from successful genomic integration. Following integration into the *Rosa26* locus, an endogenous splice acceptor (SA) enabled expression of a nucleus-localised EGFP reporter linked to a puromycin resistance cassette, puromycin N-acetyltransferase (PAC) gene, through self-cleaving T2A and P2A peptides, allowing selection of correctly targeted cells. In contrast, membrane-localised mRuby2 was driven by the constitutive EF1α promoter and was therefore expressed immediately after transfection, independently of genomic integration. Following puromycin selection and single-cell cloning, successful genomic integration was confirmed by PCR using primer pairs in which one primer annealed to the Rosa26 genomic sequence outside the homology arm and the other annealed within the integrated donor cassette (Fig. 1B). The distinct subcellular EGFP and mRuby2 fluorescence was assessed under a confocal microscope (Fig. 1C). A homogeneous dual-fluorescent cell population was observed in the established stable cell line, with EGFP in all the nuclei and mRuby2 delineating plasma membranes. Since Neuro-2a cells can be differentiated into neuron-like cells, we next investigated whether the generated stable cell line can also extend neurites, thereby providing a more closely related neuronal-like spatially resolved dual-fluorescent cell model. After FBS deprivation and retinoic acid (RA) supplementation in the culture medium, we observed neurite formation 3-5 days after the start of differentiation (Fig. 1D). The resulting differentiated cells maintained the spatially resolved dual-fluorescent phenotype, providing a neuronal-like reporter model.

**Figure 1.**
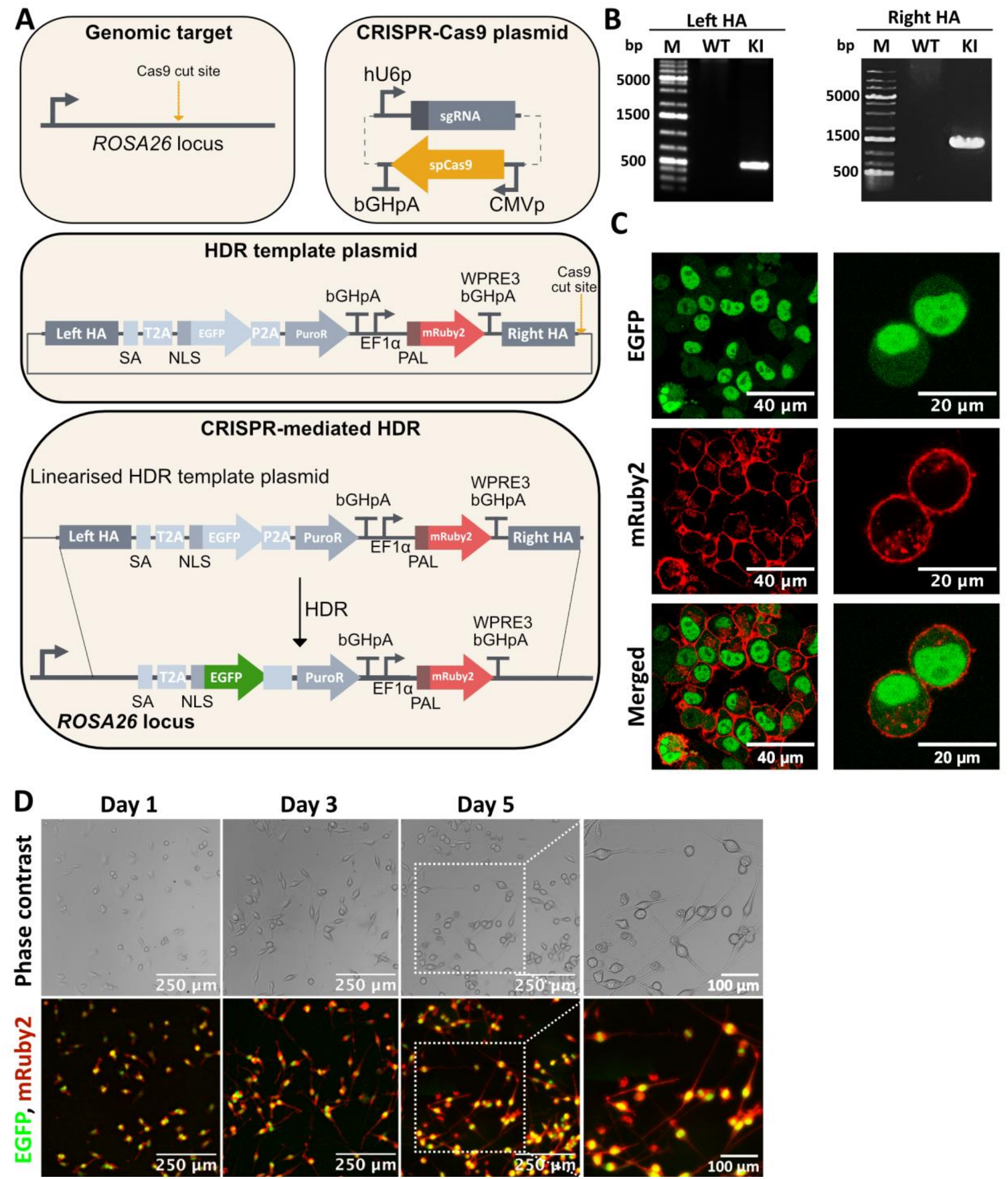
The generation of stable EGFP, mRuby2 and puromycin resistance gene overexpression in Neuro-2a cells. **A** – EGFP, mRuby2 and puromycin resistance gene knock-in scheme using CRISPR-mediated homology-directed repair (HDR). SpCas9 with a *Rosa26* locus-targeting sgRNA was used to induce a double-stranded DNA break in the Neuro-2a cell genome and to linearise the HDR template plasmid, which was flanked by left- and right-homology arms (HA) to facilitate integration. HDR template encoded a splicing acceptor (SA) followed by the Kozak signal and the *EGFP* gene with a nuclear localisation signal (NLS), P2A self-cleavage motif, puromycin resistance gene (PuroR), woodchuck hepatitis virus posttranscriptional regulatory element (WPRE3), and SV40 polyadenylation sequence (SV40pA). Downstream, the expression of the mRuby2 gene with a palmitoylation signal (PAL) was regulated by the EF1α promoter and transcriptional regulatory sequences, WPRE3, and bGHpA. After CRISPR-mediated HDR, EGFP and PuroR expression was regulated by the endogenous *Rosa26* locus, while the exogenous EF1α promoter regulated mRuby2 expression. **B** – Targeted DNA sequence integration into the Neuro-2a genome confirmed by PCR. Left and right homology arm integration was confirmed by two PCR reactions, while no PCR product was obtained using wild-type Neuro-2a. **C** – Representative confocal microscopy images of the stable Neuro-2a reporter cell line demonstrating homogeneous expression of nuclear EGFP and plasma membrane-localised mRuby2. Low-magnification images are shown on the left, and corresponding higher-magnification images are shown on the right. Scale bar: 40 μm; zoomed-in image scale bar: 20 μm. **D** – Neuro-2a KI: EGFP-mRuby2-PuroR cell line differentiation into neural-like cells using fetal bovine serum (FBS) depletion and addition of retinoic acid (RA). Scale bar: 250 μm, zoomed-in image scale bar: 100 μm.

### Optimisation of culture conditions with puromycin for the established Neuro-2a KI: EGFP-mRuby2-PuroR reporter cell line

As the generated Neuro-2a cells contain a puromycin resistance gene, we investigated whether continued puromycin exposure could be used to maintain a homogeneous reporter-positive population and improve the EGFP fluorescence signal for more sensitive detection of fluorescence changes following genome editing. Different puromycin concentrations were evaluated based on EGFP fluorescence intensity, cell density, and cell death staining to identify conditions that enhanced reporter stability without compromising cell growth and viability (Fig. 2). Widefield microscopy revealed a clear difference in cell culture with varying puromycin conditions from 0.25 μg/ml to 1.5 μg/ml (Fig.2 A). After 48 hours, we observed a 2.16-fold increase (*p* = 0.0035) in EGFP fluorescence intensity when using 0.5 μg/ml of puromycin (Fig. 2B). With a lower dose of 0.25 μg/ml of puromycin, there was no statistically significant difference between this group and the control (*p* = 0.2622). After 72 hours, only 0.5 μg/ml of puromycin had increased EGFP fluorescence intensity compared to the untreated control, about 1.57-fold (*p* = 0.0382), whereas 1.5 μg/ml of puromycin reduced EGFP fluorescence intensity by about 4-fold compared with untreated cells (*p* = 0.0047). These results identified 0.5 μg/ml of puromycin as a suitable concentration to enrich for cells with higher EGFP fluorescence, while at higher concentrations (1 μg/ml) the effect was not detected. Therefore, changes in overall cell density were quantified at 48 and 72 h as an integrated measure of the effects of puromycin on the cell population (Fig. 2D, E). At all puromycin concentrations, we observed a statistically significant decrease in cell density compared with the control at both 48 and 72 hours. Increasing puromycin concentrations resulted in a progressive reduction in cell density. Pairwise comparisons demonstrated statistically significant differences between all puromycin concentrations (Fig. 2D, E). To determine whether the reduction in cell density was associated with puromycin-induced cytotoxicity, cell death was quantified after 48 and 72 hours using a Sytox Red viability stain (Fig. 2F, G, H). After 48 hours, there were statistically significantly more dead cells in cultures treated with 1.0 μg/ml (*p* = 0.0413) and 1.5 μg/ml (*p* < 0.0001) of puromycin than in the control. After 72 hours, the same differences were observed, with significantly more dead cells at puromycin concentrations of 1.0 μg/ml (*p* = 0.0003) and 1.5 μg/ml (*p* < 0.0001) compared to the untreated control. After 72 hours, we observed increased dead cell fraction at 0.5 μg/ml puromycin condition (17.48%), but there was no statistically significant difference compared to the control (*p* = 0.2342). These results suggest that 0.5 μg/ml puromycin is the optimal concentration for enhancing EGFP fluorescence intensity without significant cytotoxicity.

**Figure 2.**
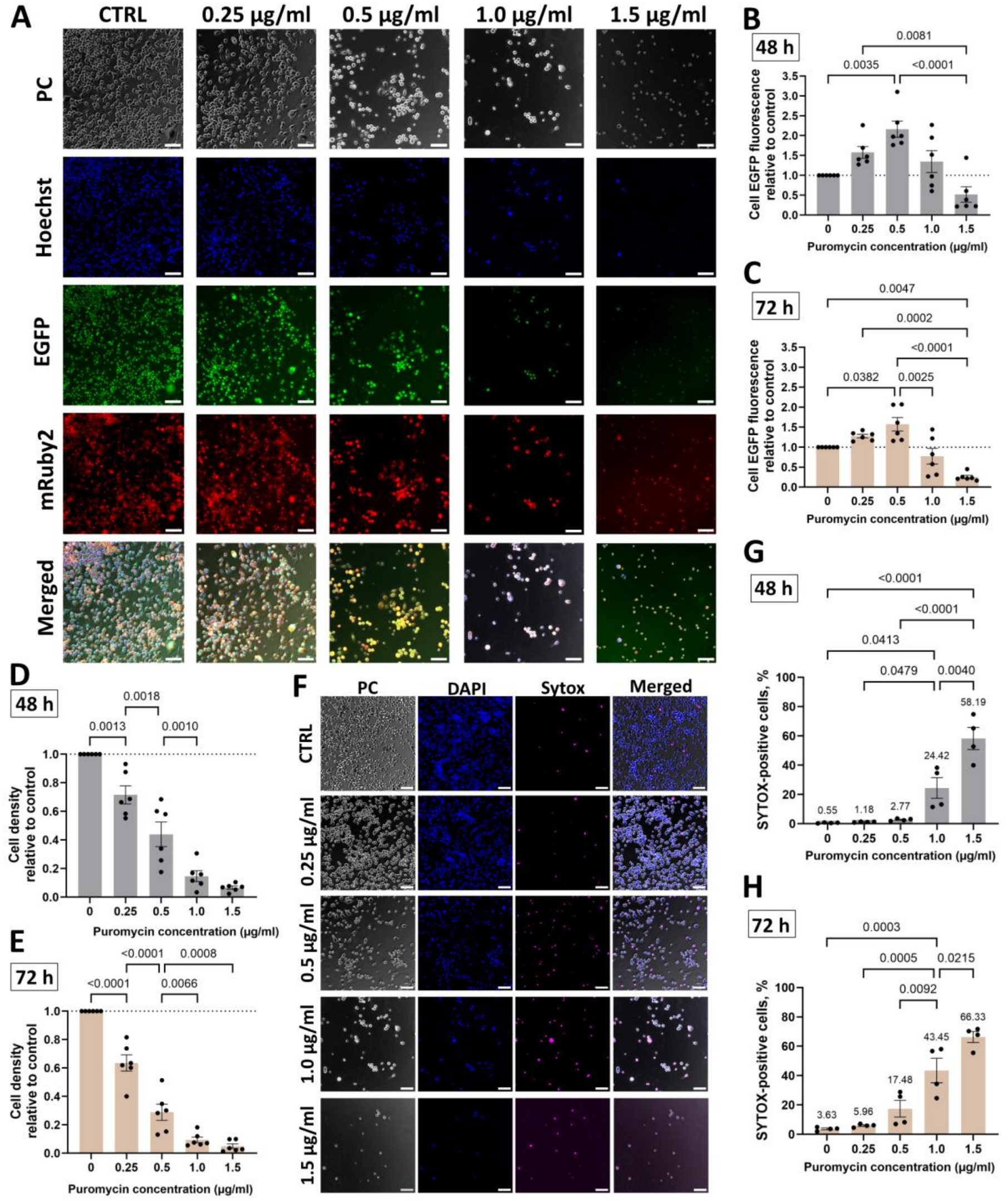
Optimisation of puromycin concentration for Neuro-2a KI: EGFP-mRuby2-PuroR cell line culturing conditions. **A** – Representative widefield microscopy images of the dual fluorescent Neuro-2a cell line culture using varying puromycin concentrations. **B, C**– Quantification of cell EGFP fluorescence relative to puromycin-untreated cells after 48 and 72 hours after puromycin addition. **D, E** – Quantification of cell density relative to puromycin-untreated cells after 48 and 72 hours after puromycin addition. **F** – Representative widefield microscopy images of cell viability investigation using Sytox Red dead cell stain in dual fluorescent Neuro-2a cell line culture using varying puromycin concentrations. **G, H**– Quantification of Sytox-positive cell percentage in dual fluorescent Neuro-2a cell line culture 48 and 72 hours after puromycin addition. Data presented as means ± standard error of the mean (n = 4 or 6 independent biological replicates). Means were compared by repeated-measures one-way ANOVA and *post hoc* Tukey test. *p* values < 0.05 were considered significant. Scale bar: 100 μm.

### Evaluation of CRISPR-Cas9 genome editing tools on the Neuro-2a KI: EGFP-mRuby2-PuroR reporter cell line

To evaluate the versatility of the generated dual-fluorescent Neuro-2a cell line for genome-editing applications, we next tested a range of CRISPR-Cas9 genome-editing tools (Fig. 3). We investigated two variants of Cas9 nucleases and three different delivery approaches. As a benchmark nuclease, we first evaluated SpCas9 delivered as a ribonucleoprotein (RNP) complex. The editing activity of the SpCas9 RNP was assessed by targeting the EGFP gene (Fig. 3A, C). Three days after transfection, EGFP targeting resulted in a significant reduction in the percentage of EGFP-positive cells to approximately 20% compared with the non-targeting RNP control (*p* < 0.0001). In contrast, no significant difference was observed between the non-targeting RNP and the untreated control (*p* = 0.9971), indicating that the non-targeting RNP did not induce detectable nonspecific changes in EGFP fluorescence. Five days after transfection, the percentage of EGFP-positive cells did not differ significantly from that observed at three days (*p* = 0.0791). These results suggest that peak SpCas9 RNP activity was observed after three days, with no further significant reduction in EGFP-positive cells.

**Figure 3.**
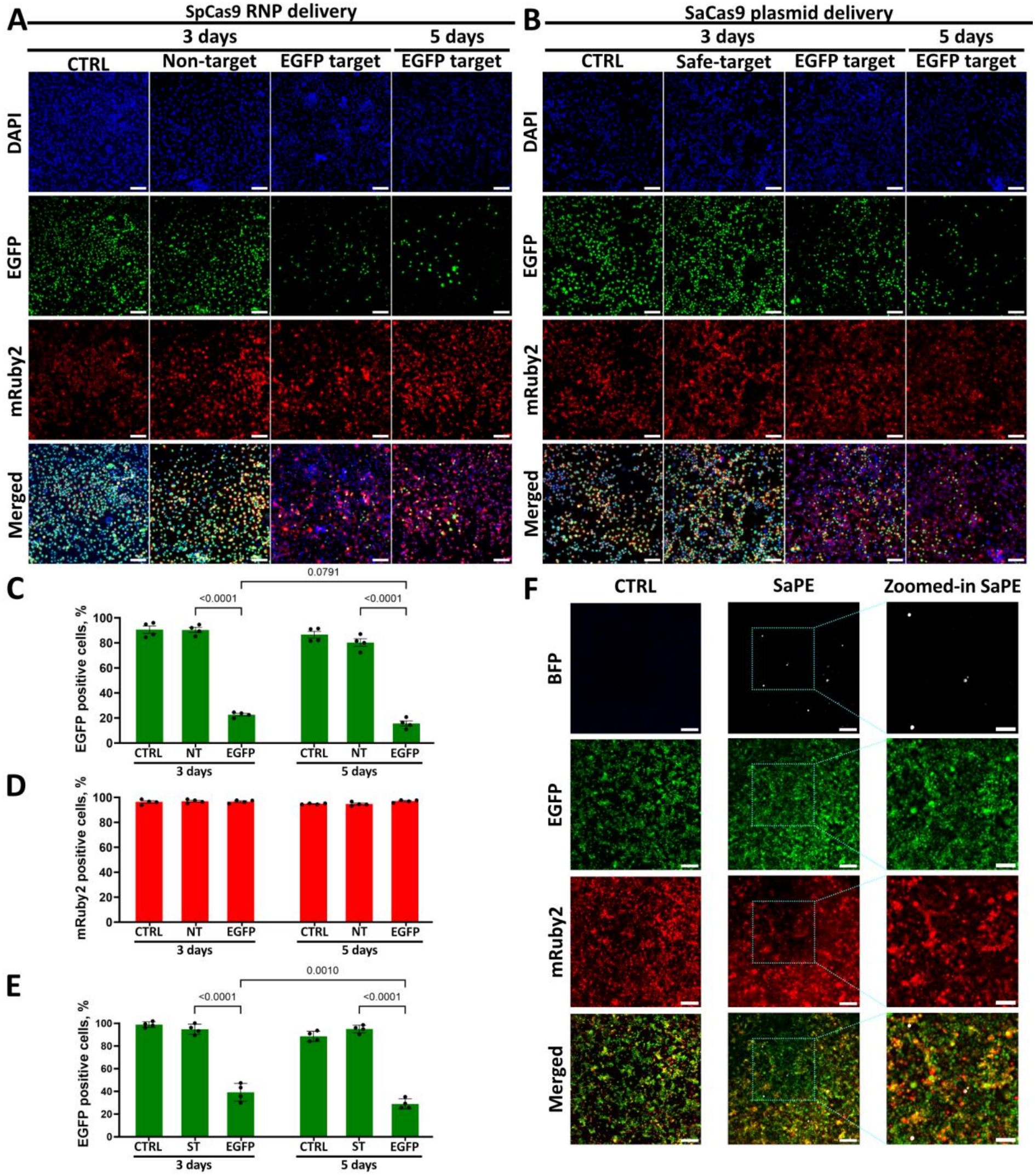
Evaluation of CRISPR-Cas9 genome editing tools in the Neuro-2a KI: EGFP-mRuby2-PuroR cell line. **A** – Representative widefield microscopy images of the dual fluorescent Neuro-2a cell line following transfection with TrueCut™ v2 SpCas9 ribonucleoprotein (RNP) complexes and TrueGuide™ sgRNAs targeting *EGFP* or a non-targeting control; scale bar 100 μm. **B** – Representative widefield microscopy images of the dual fluorescent Neuro-2a cell line following plasmid transfection with SaCas9 and sgRNAs targeting either the safe-harbour locus Rosa26 (safe-target control) or *EGFP*; scale bar 100 μm. **C** – Quantification of EGFP-positive cells three or five days after SpCas9–sgRNA ribonucleoprotein (RNP) complex delivery; CTRL – non-transfected cells, NT – non-targeting sgRNA. **D** – Quantification of mRuby2-positive cells three or five days after SpCas9–sgRNA ribonucleoprotein (RNP) complex delivery; CTRL – non-transfected cells, NT – non-targeting sgRNA. **E** – Quantification of EGFP-positive cells three or five days after SaCas9 and sgRNA plasmid delivery; CTRL – non-transfected cells, ST – safe-targeting sgRNA. **F** – Representative widefield microscopy images of the dual fluorescent Neuro-2a cell line following plasmid transfection with a SaCas9 prime-editing (PE) system for EGFP to BFP conversion. Scale bar: 200 μm, zoomed-in image scale bar: 100 μm. Data presented as means ± standard error of the mean (n = 4 independent biological replicates). Means were compared by repeated-measures one-way ANOVA and *post hoc* Tukey test. *p* values < 0.05 were considered significant.

To further assess the specificity of the dual-reporter system, we quantified the mRuby2-positive cell population under the same experimental conditions. In contrast to the observed reduction in EGFP-positive cells following EGFP-targeting SpCas9 RNP delivery, the percentage of mRuby2-positive cells remained stable at approximately 94–97% across all treatment groups and time points (Fig. 3D). These results demonstrate that the observed reduction in EGFP-positive cells was not accompanied by a comparable loss of the second fluorescent reporter, thereby supporting the use of mRuby2 as an internal fluorescent control for target-specific editing measurements.

As a Cas9 variant with a different PAM-recognition specificity, we next investigated the activity of SaCas9 nuclease using a different delivery approach in which the SaCas9 nuclease was delivered as a plasmid together with the EGFP-targeting or safe-targeting to Rosa26 locus sgRNAs (Fig. 3B, E). Three days after plasmid-encoded SaCas9 and sgRNA transfection, we observed a significant reduction in the percentage of EGFP-positive cells to 39% compared with the safe-targeting control (*p* < 0.0001) (Fig. 3E). Five days after transfection with the plasmid-encoded SaCas9 complex, we observed a further significant reduction in EGFP-positive cells to 29% (*p* = 0.001) (Fig. 3E). With a sgRNA safe-targeting the Rosa26 locus, we did not observe any EGFP-positive cells reduction at either timepoint when compared to the untreated control.

We next investigated whether the generated dual-fluorescent cell line could be used to evaluate more complex Cas9-based genome-editing technologies, such as prime editing (PE). We evaluated SaCas9-based prime editing (SaPE) using plasmid-encoded delivery of the editing components. To enable detection of SaPE-mediated editing, the reporter cell line was generated with a single-nucleotide substitution (c.204C>A) already present in the EGFP sequence, thereby creating a suitable SaCas9 PAM and allowing conversion of the EGFP reporter to BFP following the intended prime-editing event. Five days after plasmid-based delivery of the SaPE components, sparse BFP-positive cells were observed, indicating that SaCas9-mediated prime editing could be detected using the generated reporter cell line (Fig. 3F). Although the observed BFP-positive cells provide proof-of-principle evidence for SaPE activity in this reporter system, the relatively low number of edited cells indicates that optimisation of the editing conditions is required to achieve higher editing efficiency.

Since adeno-associated viral (AAV) delivery is widely used for genome editing approaches (37–39), we also tested whether AAV vectors could be used in our developed cell reporter. We employed SaCas9 nuclease to knock out EGFP after AAV delivery using a broad-spectrum DJ capsid, suitable for *in vitro* assays (40) (Fig. 4). SaCas9 was packaged together with either an EGFP-targeting sgRNA or an sgRNA targeting the Rosa26 safe-harbour locus as a control.

**Figure 4.**
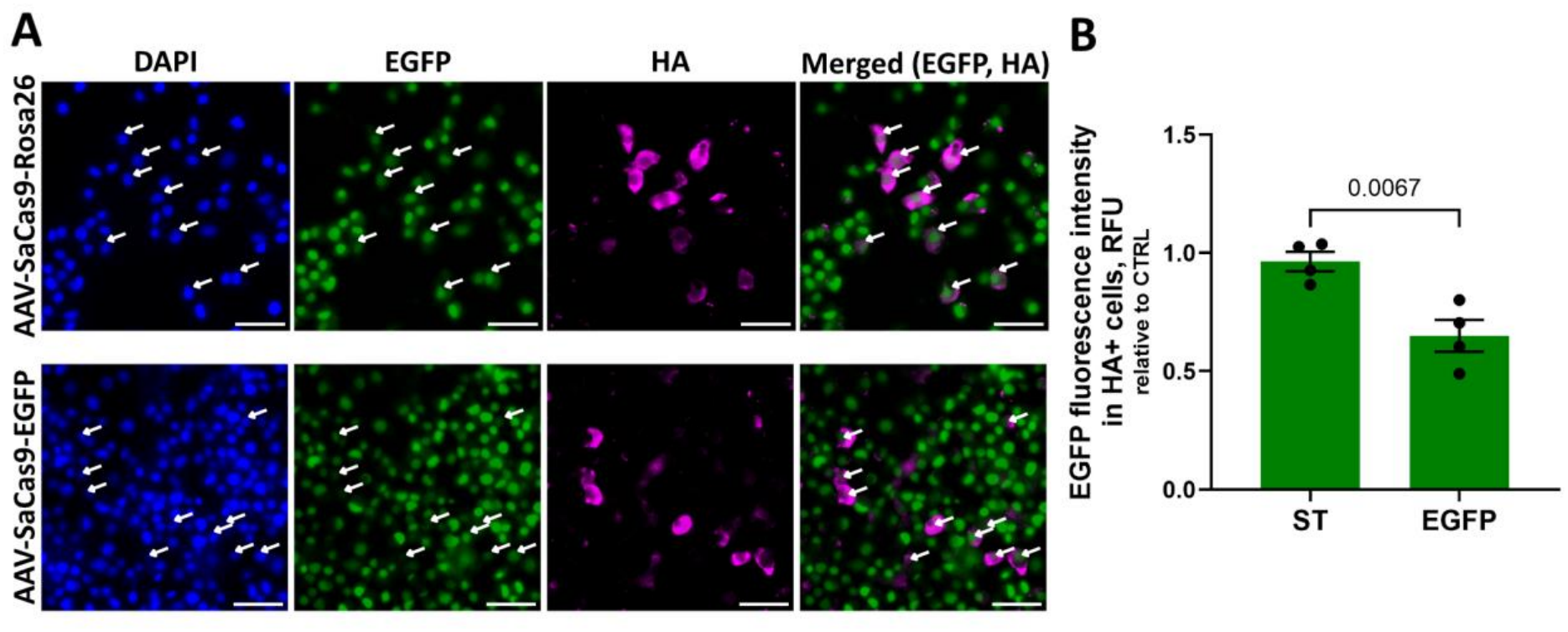
SaCas9-mediated EGFP knock-out after adeno-associated viral (AAV) DJ delivery in the Neuro-2a KI: EGFP-mRuby2-PuroR cell line. **A** – Representative widefield microscopy images of the dual fluorescent Neuro-2a cell line after two repeated transductions with AAV vectors encoding HA-tagged SaCas9 together with either an EGFP-targeting sgRNA (EGFP) or a Rosa26 safe-target (ST) control sgRNA. Cells were imaged 3 days after the second transduction. White arrows indicate transduced cells, identified by HA staining. Scale bar: 50 µm. **B –** Quantification of EGFP fluorescence intensity in HA-positive cells, normalised to non-treated control. Means were compared by a paired t-test. *p* values < 0.05 were considered significant.

Neuro-2a cells were transduced twice with the AAVs, and six days after the first infection, transduced cells were identified by staining for the HA tag fused to SaCas9 (Fig. 4A). Within the HA-positive population, EGFP fluorescence was significantly lower with the EGFP-targeting sgRNA than with the *Rosa26* targeting control (mean normalised fluorescence 0.65, *p* = 0.0067; Fig. 4B). These results show that AAV-delivered SaCas9 is active in the dual-fluorescent reporter line and that the line can be used to investigate viral delivery.

### Multiplexed targeting of EGFP and mRuby2 on the Neuro-2a KI: EGFP-mRuby2-PuroR reporter cell line

Having established efficient knock out of EGFP, we next asked whether both fluorescent reporters could be edited simultaneously by testing two different nucleases in one experiment. First, we investigated how SpCas9 knocked out the mRuby2 fluorescent reporter 3 and 5 days after transfection (Fig. 5A, B). We identified that even after three days, only 50% of cells were mRuby2-positive (*p* < 0.0001), although after five days the proportion of mRuby2-positive cells decreased even more to 29% (*p* = 0.0059), while EGFP-positive cells remained constant throughout the experimental groups, reflecting the specificity of mRuby2 targeting by the SpCas9-sgRNA complex (Fig. 5B). To test if the previously used SaCas9-encoding plasmid could be used simultaneously with SpCas9, we transfected both plasmids encoding these nucleases together with their two sgRNAs, one targeting EGFP and one targeting mRuby2 or their corresponding safe and non-targeting guides as respective controls (Fig. 5C-G). Each Cas9-sgRNA complex was tested alone and in all possible combinations (EGFP, mRuby2, and controls), and editing was analysed by widefield microscopy 3 days after transfection (Fig. 5C). The proportions of EGFP-positive and mRuby2-positive cells decreased significantly only when the corresponding targeting guide was present with its nuclease (*p* < 0.0001), whereas the other fluorescent protein remained at control levels (Fig. 5D). For SaCas9 targeting EGFP, co-transfection with a plasmid encoding the other nuclease (SpCas9) led to a small and only marginally significant difference in editing compared with SaCas9 alone (*p* = 0.0419), while for SpCas9 targeting mRuby2, co-transfection with SaCas9 had no significant effect (Fig. 5D).

**Figure 5.**
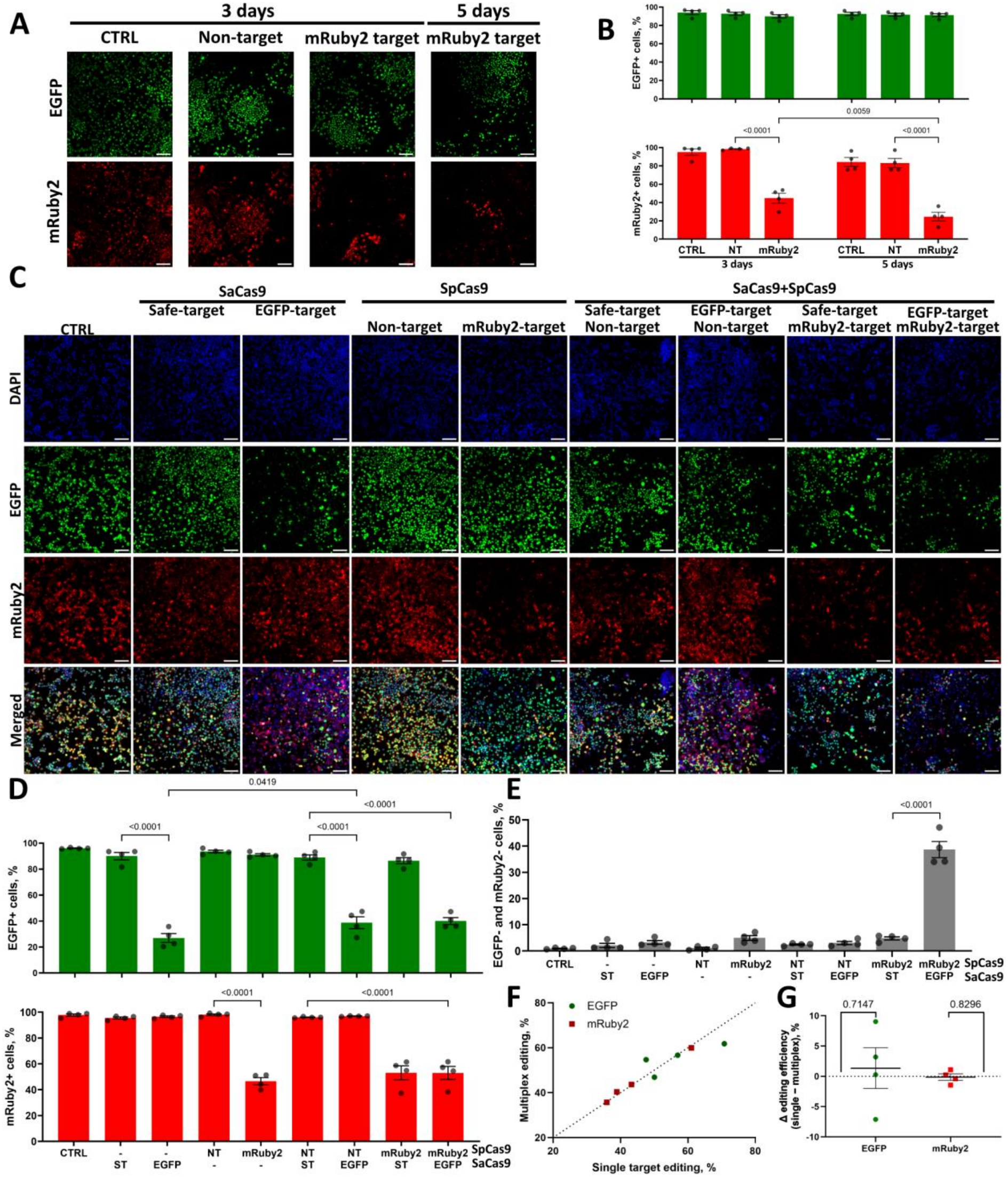
Multiplexed editing in the Neuro-2a KI: EGFP-mRuby2-PuroR cell line. **A** – Representative widefield microscopy images of the dual fluorescent Neuro-2a cell line following transfection with a plasmid encoding SpCas9 targeting mRuby2 or a non-targeting control. Scale bar: 100 μm. **B** – Quantification of EGFP- and mRuby2-positive cells three or five days after SpCas9 and sgRNA plasmid delivery; CTRL – non-transfected cells, NT – non-targeting sgRNA. **C** – Representative widefield microscopy images of the dual fluorescent Neuro-2a cell line following transfection with plasmid encoding SpCas9 targeting mRuby2 or a non-targeting control and/or SaCas9 targeting EGFP or a safe-targeting control. Scale bar: 100 μm. **D** – Quantification of EGFP- and mRuby2-positive cells three days after SpCas9 or SaCas9 and sgRNA plasmid delivery; CTRL – non-transfected cells, NT – non-targeting sgRNA, ST – safe-targeting sgRNA. **E** – Quantification of double EGFP- and mRuby2-negative cells three days after SpCas9 or SaCas9 and sgRNA plasmid delivery; CTRL – non-transfected cells, NT – non-targeting sgRNA, ST – safe-targeting sgRNA. **F** – Quantification of editing efficiency of SaCas9 targeting EGFP (green circles) and SpCas9 targeting mRuby2 (red squares) in single-target conditions (x-axis – the other nuclease was delivered with a non-targeting guide) versus multiplex conditions (y-axis – both targeting guides delivered). The dashed line indicates no difference between conditions. **G** – Difference in editing efficiency between single-target and multiplex conditions for each experiment (single-target minus multiplex, percentage points). Data presented as means ± standard error of the mean (n = 4 independent biological replicates). Means were compared by repeated-measures one-way (**D**) or two-way (**B**) ANOVA and *post hoc* Tukey test. Differences between single-target and multiplex editing were tested against 0 using a one-sample t-test (**G**). *p* values < 0.05 were considered significant.

We next determined how many cells with a double knock-out could be obtained after co-transfection with different Cas9-sgRNA combinations (Fig. 5E). When both targeting guides were delivered with their respective nucleases (SaCas9 with EGFP sgRNA and SpCas9 with mRuby2 sgRNA), 39% of cells were double-negative, significantly more than in any other group (*p* < 0.0001). Groups with a single targeting guide or combinations with one non-targeting guide did not differ significantly from the non-transfected control (Fig. 5E).

To assess whether our dual-fluorescent cell line could be used to evaluate two different genome-editing tools simultaneously, we correlated single-target editing with multiplex editing (Fig. 5F). Since editing efficiencies may differ between single-plasmid and two-plasmid delivery due to variation in transfection conditions, we included only two-plasmid co-transfection groups for this comparison. Single target editing was calculated from groups in which one targeting guide was combined with the other nuclease, which carried a non-targeting or safe-targeting control guide. Editing with SpCas9 targeting mRuby2 was similar in single and multiplex conditions, with data points lying close to the diagonal, whereas for SaCas9 targeting EGFP some independent experiments deviated from it (Fig. 5F). However, the difference between single- and multiplex-editing (Δ editing efficiency) was not significantly different from 0 for either EGFP or mRuby2 targeting (Fig. 5G).

## Discussion

In this study, we generated and characterised a stable dual-fluorescent Neuro-2a KI: EGFP-mRuby2-PuroR reporter cell line designed to facilitate the evaluation of genome-editing tools in neuronal-like cells. Using CRISPR-mediated homology-directed repair (HDR), we generated a homogeneous cell population with stable EGFP fluorescence localised to the nucleus, while mRuby2 retained its fluorescence at the plasma membrane (Fig. 1A-C). Importantly, the fluorescence profiles of both reporters remained stable following differentiation of the Neuro-2a cells into a neural-like phenotype with prominent neurite outgrowth (Fig. 1D). The stable and distinct subcellular fluorescence patterns after differentiation demonstrate that the reporter cell line is still able to transition toward a neuronal phenotype, supporting its potential application for genome-editing studies as a neuronal cell model. Various dual-fluorescent reporter systems have previously been developed to assess genome-edited cells, with some implemented through co-transfection of episomal reporter constructs (41,42) and others established as stable genomic reporter cell lines (43,44). However, these studies have predominantly been performed in HEK293T cells. Therefore, our Neuro-2a dual-fluorescent reporter provides an additional neuronal cellular context for evaluating genome-editing tools, including the complexity of differentiation.

Since the generated KI cell line contains a puromycin resistance gene within the integrated reporter cassette, we investigated whether a low concentration of puromycin could be used to maintain selection pressure without inducing cytotoxicity (Fig. 2). Although 1 µg/ml puromycin is commonly used for long-term maintenance (45), our results revealed that 0.5 µg/ml yielded the highest EGFP fluorescence intensity (Fig. 2A-C), while no significant increase in cell death was observed (Fig. 2F-H). Therefore, the 0.5 µg/mL puromycin concentration could potentially be used to maintain a more homogeneous and stable EGFP fluorescence signal, facilitating the detection of subtle changes associated with genome-editing activity. However, puromycin was not used in the subsequent experiments of this study. Its use for routine maintenance of this cell line could be considered in future work, after first evaluating its effect on transfection and genome-editing efficiency.

Furthermore, the dual-fluorescent reporter systems used for genome-editing applications in other studies generally lack spatially distinct fluorescent signals (41–44). Although spatially resolved dual-fluorescent reporters have been described for other applications (46,47), their use as a stable reporter platform for evaluating genome-editing tools has been explored less extensively. In this study, we evaluated different EGFP-targeting CRISPR-Cas9 editors to assess the applicability of our spatially resolved dual-fluorescent Neuro-2a reporter cell line (Fig. 3).

The commonly used benchmark SpCas9 nuclease, delivered as an RNP complex, resulted in a pronounced reduction in the percentage of EGFP-positive Neuro-2a cells, with no significant difference between the third and fifth days after transfection (Fig. 3A, C). In contrast, plasmid-based delivery of SaCas9 resulted in a progressive reduction in EGFP-positive cells between the third and fifth days after transfection (Fig. 3B, D). This difference may be partly attributable to the distinct delivery modalities, as RNP delivery provides pre-assembled Cas9 protein and sgRNA directly to the cells, whereas plasmid-based delivery requires intracellular expression of the Cas9 nuclease before genome editing can occur. Also, some studies have shown that RNP can be transfected more efficiently due to the greater toxicity of nucleic acids such as plasmid DNA (48,49). These results demonstrate that the Neuro-2a KI: EGFP-mRuby2-PuroR reporter cell line can detect differences in genome-editing activity and temporal editing profiles across distinct CRISPR-Cas9 platforms. To assess the specificity of the dual-reporter response, we monitored the mRuby2 signal following SpCas9 RNP-mediated EGFP targeting. In contrast to the pronounced reduction in EGFP-positive cells, the proportion of mRuby2-positive cells remained stable across the treatment groups and time points (Fig. 3D). This stability supports the use of mRuby2 as an internal fluorescent reference, allowing changes in the EGFP signal to be distinguished from nonspecific alterations in overall fluorescence or cell status. In addition, the membrane localization of mRuby2 provides spatial information on the cell boundary, which can facilitate cell identification and segmentation during image analysis. Conversely, when targeting mRuby2 with the benchmarking nuclease SpCas9, we observed the same pattern as with plasmid-encoded SaCas9 targeting EGFP: the percentage of mRuby2-positive cells decreased significantly after three days and declined further after five days, while the percentage of EGFP-positive cells remained unchanged (Fig. 5 A, B). Thus, the spatially resolved dual-fluorescent configuration provides both an editing-sensitive readout and stable cellular and nuclear references, supporting quantitative image-based analysis.

Beyond conventional Cas9-mediated EGFP disruption, we further explored whether the reporter could be adapted to detect prime editing. Because SaCas9-based prime editing requires a suitable PAM sequence at the target site, we introduced a single-nucleotide modification into the EGFP sequence to create an appropriate SaCas9 PAM while enabling conversion of the EGFP reporter to BFP following the intended editing event. Following plasmid-based delivery of the SaCas9 prime-editing components, we observed BFP-positive cells five days after transfection, providing proof-of-principle that the adapted reporter can detect SaCas9-mediated prime-editing events (Fig. 3F). However, only a limited number of BFP-positive cells were observed. This observation is consistent with the generally lower and more variable efficiencies reported for prime editing, although editing efficiency is highly dependent on the target sequence, pegRNA design, cell type, and experimental conditions (50). This indicates that further optimisation of the prime-editing components would be required to achieve higher editing efficiencies. Similarly low editing of the reverse conversion (BFP to GFP) has been reported at genomic targets with base editors, whereas efficiency was several-fold higher when the target was located on a plasmid (10). This highlights that precise editing in the genome can be rather inefficient unless it is optimised.

Since adeno-associated viral (AAV) delivery is still a widely used platform for *in vivo* gene delivery (51), with smaller genome editors delivered in a single vector and larger editors split across a dual-AAV system (52), we investigated AAV-DJ-mediated delivery of SaCas9 and sgRNA. With an EGFP-targeting sgRNA, EGFP fluorescence decreased but was not abolished (Fig. 4). This could be explained by delayed Cas9 expression due to the rate-limiting second-strand synthesis step of AAV (53) and the persistence of EGFP made before gene disruption, given its reported half-life of about 26 h (54). Nevertheless, the significant difference relative to the Rosa26 control indicates Cas9 activity delivered by AAVs (Fig. 4), demonstrating that the dual-fluorescent cell model could be used to investigate the viral delivery of genome-editing tools prior to *in vivo* studies.

Beyond evaluating each genome editor separately, the dual-fluorescent cell line also allowed us to evaluate two editors simultaneously (Fig. 5C-G). When both targeting complexes were used together, 39% of cells became double-negative (Fig. 5E). Editing efficiency of each nuclease was maintained in multiplex conditions: SpCas9 targeting mRuby2 performed similarly in single and multiplex settings, whereas SaCas9 targeting EGFP showed more variable deviations between independent experiments, although the mean difference from single-target editing did not differ significantly from 0 for either reporter (Fig. 5G). The larger variation for SaCas9 targeting EGFP could arise from variability in transfection between experiments, two plasmids competing for transcription and translation resources (55) or reduced cell viability due to DNA damage from multiple on-target cuts (56), but we did not test these explanations directly.

Importantly, we demonstrated that this model can be used to benchmark two editors in parallel using microscopy alone by targeting two different fluorescent proteins, with safe-target controls that account for reporter loss unrelated to editing. Overall, the ability to evaluate various Cas9 variants and delivery modalities underscores the reporter platform’s flexibility in assessing emerging genome-editing technologies in a neuronal-like cell lineage.

## Conclusions

In this study, we have developed a dual-fluorescent neuroblastoma cell line that expresses EGFP in the nucleus and mRuby2 at the plasma membrane. The Neuro-2a KI: EGFP-mRuby2-PuroR reporter cell line can be used to detect editing using different Cas9 genome-editing tools and various delivery modalities, including adeno-associated viruses. The dual-fluorescent design allows either single editing, with the other fluorescent protein serving as an internal control and marker for microscopy image analysis, or multiplex editing for simultaneous evaluation of two genome-editing tools. This platform provides an initial, simple, microscopy-based system for benchmarking novel genome editors in a cellular context different from the commonly used HEK293T cells.

## List of abbreviations

AAVs: adeno-associated viral vectors
BFP: blue fluorescent protein
EGFP: enhanced green fluorescent protein
HDR: homology-directed repair
KI: knock-in
NT: non-targeting sgRNA
PE: prime editing
PuroR: puromycin resistance gene
RNP: ribonucleoprotein
ST: safe-targeting sgRNA
T7E1: T7 Endonuclease I

## Declarations

### Ethics approval and consent to participate

Not applicable

### Consent for publication

Not applicable

### Availability of data and materials

All data generated or analysed during this study are included in this published article and its supplementary information files. If specific data are believed to be missing, that data is available from the corresponding author upon request.

## Authors’ contributions

E.D.V., N.D., V.K.K., R.T., S.K. and U.N. designed the research, analysed the data and wrote the manuscript. E.D.V.: investigation, validation, conceptualisation, visualisation; N.D.: methodology, validation, conceptualisation; V.K.K.: methodology, investigation; R.T.: investigation; S.K.: methodology, conceptualisation; U.N.: supervision, conceptualization, project administration, funding acquisition. All authors reviewed the manuscript and approved the final version.

